# Comparative CFD analysis of pulmonary hemodynamics in a sheep model of Fontan Circulation

**DOI:** 10.64898/2026.12.15.774298

**Authors:** Nicholas C. Dorn, Fahd Taha, Cameron DeShetler, Junya Matsuda, John M. Kelly, Christopher K. Breuer, Alison L. Marsden, Jason M. Szafron

**Affiliations:** Department of Chemical Engineering, Stanford University, Stanford, CA, USA; Division of Pediatric Cardiology, Department of Pediatrics, Stanford University School of Medicine, Stanford, CA, USA; Center for Regenerative Medicine, Abigail Wexner Research Institute at Nationwide Children’s Hospital, Columbus, OH, USA; Department of Bioengineering, Stanford University, Stanford, CA, USA; Department of Biomedical Engineering, Carnegie Mellon University, Pittsburgh, PA, USA

**Keywords:** Fontan circulation, computational fluid dynamics, boundary conditions, multiscale modeling, pulmonary arteries, ovine model

## Abstract

**Purpose:** The Fontan circulation routes systemic venous return directly to the pulmonary arteries, reducing pulmonary flow pulsatility. Distal pulmonary vascular remodeling is increasingly implicated in late Fontan failure, yet the distal mechanobiological environment cannot be measured clinically, and computational studies have focused on the cavopulmonary connection. We present a subject-specific multiscale modeling framework applied to a chronic ovine model of Fontan circulation.

**Methods:** Pulmonary artery models were constructed from magnetic resonance imaging (MRI) of three Fontan and three sham-operated control sheep 15–17 months after surgery. Three-dimensional (3D) computational fluid dynamics simulations were coupled to structured-tree impedance boundary conditions representing the distal vasculature. Tree stiffness, tapering, and asymmetry parameters were calibrated to catheter-measured main pulmonary artery (MPA) pressures and MRI-derived flow splits through an iterative zero-dimensional (0D)–3D tuning loop.

**Results:** Calibration reduced the mean pressure root-mean-square error from 13.2 to 1.2 mmHg, with a mean absolute error of 2.5 percentage points in right pulmonary artery flow split. Compared with controls, Fontan animals exhibited lower peak and pulse pressures, elevated MPA vorticity from competing caval inflows, and reduced oscillatory shear index. The optimized compliance parameter was markedly lower in Fontan animals, indicating stiffer, less compliant distal vessels. Within the calibrated trees, Fontan animals showed faster wave propagation, undamped transmission of flow pulsatility to the distal vessels, and higher steady impedance.

**Conclusion:** The hemodynamic consequences of Fontan physiology extend from the proximal pulmonary arteries into the pre-capillary vasculature. Structured-tree models can quantify otherwise inaccessible distal mechanobiological stimuli from clinically available data.

## 1 Introduction

The Fontan procedure is the standard-of-care palliative strategy for patients with single-ventricle congenital heart disease, routing systemic venous blood directly to the pulmonary arteries in the absence of a subpulmonary ventricle [1, 2]. This physiology has enabled survival into adolescence and adulthood for a growing population of patients, particularly with modern staged palliation and refinements in surgical technique [3, 4]. However, without a subpulmonary ventricle, the Fontan circulation remains fundamentally non-physiologic, characterized by chronic systemic venous hypertension and reduced mean pulmonary artery pressures, in part due to decreased pulsatility of flow through the pulmonary arteries [4, 5]. Indeed, this altered hemodynamic state has been termed “the Fontan Paradox”, where these deviations from the typical hemodynamics contribute to progressive multisystem morbidity and late Fontan failure. Despite the palliative success of the Fontan circulation, these late-term effects motivate continued investigation of the vascular factors that govern long-term performance [4, 5].

With the lack of overt pulmonary hypertension in the Fontan circulation, there was little focus on adverse remodeling in the pulmonary vasculature of these patients in the early years following introduction of the procedure. Yet, there is mounting clinical evidence of distal vascular disease and impaired pulmonary vascular function. In histological sections from the lungs of Fontan patients more than 5 years after surgery, intimal hyperplasia and fibrosis have been observed in the intra-acinar arteries [6]. Cardiopulmonary exercise testing and vasodilator challenge have also shown subgroups of patients with a reduced pulmonary vascular reserve [7, 8]. These effects correlate with outcomes, as a relatively high pulmonary vascular resistance (PVR) index is predictive of Fontan failure [9]. The mechanism and pathways behind this maladaptive progression of vascular remodeling are currently unclear. It is well established that the pulmonary vascular bed responds actively to perturbations in biomechanical loading. Even modest increases in PVR or impedance, that is, resistance to pulsatile flow, can substantially elevate venous pressure, Fontan conduit pressure, and further restrict ventricular preload and reduce cardiac output [9, 10].

Beyond bulk resistance alone, there is increasing evidence that the Fontan circulation exposes the pulmonary vasculature to an abnormal mechanobiological environment characterized by reduced pulsatility, altered wave transmission through the distal vasculature, and disturbed wall shear stress (WSS) in the region of the total cavopulmonary connection (TCPC) [11, 12]. Loss of pulsatile blood flow in animal models of pulmonary vascular disease and cultured pulmonary endothelial cells has been linked to endothelial dysfunction, impaired vasoreactivity, and maladaptive vascular remodeling, while longitudinal imaging studies have shown persistent abnormalities in pulmonary artery caliber and wall shear metrics after Fontan palliation [13–15]. Together, these observations support the hypothesis that chronic changes in flow waveform content and shear transmission contribute to progressive stiffening and dysfunction across both the proximal and distal pulmonary circulation in Fontan physiology.

While changes to the distal pulmonary vasculature have been established, techniques for precisely quantifying the distal mechanobiological environment using clinically available data are not widely available. Most imaging technologies, such as computed tomography (CT) and magnetic resonance imaging (MRI), give only anatomical data on the proximal vasculature, while perfusion imaging, such as lung perfusion scans, is limited to quantification of bulk flow rather than a local value of WSS. In the past 20 years, patient-specific computational modeling has substantially advanced the understanding of Fontan hemodynamics, particularly at the level of the TCPC. Crucially, simulations have been used to quantify energy loss, assess hepatic flow distribution, and evaluate alternative surgical designs [16, 17]. This body of work has been instrumental in establishing image-based computational fluid dynamics (CFD) as a tool for studying Fontan physiology and, in selected cases, for supporting surgical planning and redesign [18, 19]. However, much of the existing literature remains focused on the geometry of the Fontan conduit and its relationship to the proximal pulmonary arteries and superior vena cava, using simplified outlet boundary conditions that reproduce the proximal flow distribution while providing limited insight into the distal pulmonary vasculature. Thus, quantification of the key mechanobiological stimuli that drive progressive remodeling and stiffening remains limited. Multiscale approaches that couple subject-specific three-dimensional (3D) simulations to physiologically grounded reduced-order outlet models are needed to link measurable proximal hemodynamics with otherwise inaccessible microvascular properties [20–22].

To develop computational tools that simulate the distal vasculature, a chronic large-animal model is particularly valuable, as it provides a controlled experimental setting in which Fontan hemodynamics can be measured with standardized catheterization and advanced MRI protocols. Furthermore, the pulmonary vascular dimensions, flow rates and pressures, and heart-rate characteristics are more clinically relevant than those of small-animal preparations [23, 24]. Recent work establishing a chronic single-stage sheep Fontan model demonstrated that this platform recapitulates key features of Fontan physiology, including systemic venous hypertension and reduced effective cardiac output, making it well suited for mechanistic studies of pulmonary vascular adaptation over time [24]. In contrast to retrospective human cohorts with high inherent biological variability, we use an ovine model that enables comparison of Fontan animals against sham-operated controls of similar size and developmental stage, which helps isolate the effects of altered pulsatility and venous inflow conditions on the pulmonary circulation. Therefore, this animal model is particularly well matched to the present study, which seeks to connect subject-specific imaging and catheterization measurements with multiscale estimates of proximal and distal pulmonary hemodynamics.

Herein, we present a multiscale modeling framework for a chronic ovine Fontan model that combines subject-specific MRI and catheterization data, 3D CFD of the proximal pulmonary arteries, and structured-tree-based reduced-order modeling of the distal vasculature. By coupling 3D and reduced-order representations of the pulmonary vascular tree, our aim was to enable coupled analysis of hemodynamics in both the large vessels and the downstream microvascular network. We show that this framework would accurately reproduce measured hemodynamics across both flow profiles, while showing that the Fontan circulation is associated with altered wall shear stress and material parameters consistent with increased microvascular stiffness.

## 2 Materials and Methods

### 2.1 Study Design

Six sheep were included in this study (Figure 1): three underwent a sham surgery and served as controls (C1–C3), while three others underwent a surgical procedure to create a functionally univentricular circulation similar to the Fontan circulation (F1–F3), with the primary difference from complete single-ventricle circulation being the remaining connection between the right ventricle and the pulmonary arteries, introducing weak pulsatile flow from the coronary sinus return [24]. The Fontan sheep procedures were performed at Nationwide Children’s Hospital. The sheep were allowed to recover for 15–17 months after surgery before undergoing four-dimensional (4D) flow MRI and catheterization measurements. Cardiac MRI was performed using a 3-Tesla magnet (Siemens Medical Solutions) with a 32-channel phased-array cardiac coil at approximately 6-month intervals postoperatively. Animals were sedated with propofol (20–45 mg/kg/h) and intubated for mechanical ventilation during all MRI studies. Two-dimensional velocity-encoded phase-contrast MRI was acquired through the ascending aorta, brachiocephalic artery, descending aorta, Glenn conduit, Fontan conduit, main pulmonary artery (MPA), right pulmonary artery (RPA), and left pulmonary artery (LPA). 4D velocity-encoded phase-contrast imaging covering the thorax was also performed, along with a high-resolution 3D magnetic resonance angiogram (MRA) using a navigator respiratory-gated, ECG-gated, inversion-recovery-prepped 3D fast gradient-echo sequence. Contrast agent (gadobutrol, 0.1 mmol/kg body weight) was administered intravenously for both MRA and 4D flow sequences. Postoperative cardiac catheterizations were performed at approximately 6-month intervals. After sedation and intubation, animals were positioned in left lateral decubitus. The right internal jugular vein was cannulated, and a 9 Fr sheath (Terumo Medical Corporation) was inserted followed by an intravenous bolus of heparin (150 U/kg). Pressures were measured sequentially in the Glenn conduit, Fontan conduit, MPA, distal pulmonary arteries, and pulmonary capillary wedge position. Dedicated angiograms were obtained when veno-venous collaterals were identified. A summary of the animal-specific hemodynamic data is provided in Table 1.

**Table 1:** Animal-specific hemodynamic data. Pressures and PCWP were measured by cardiac catheterization, and flows by MRI. Pressure values are reported as systolic/diastolic/mean. Control animals report main pulmonary artery (MPA) flow, whereas Fontan animals report superior vena cava (SVC), right ventricular outflow tract (RVOT), and inferior vena cava (IVC) inflow rates. RPA, right pulmonary artery; PCWP, pulmonary capillary wedge pressure.

| Sheep ID | Pressure<br>(mmHg) | Flow (MPA or SVC/RVOT/IVC)<br>(cm<sup>3</sup>/s) | RPA flow<br>fraction (–) | PCWP<br>(mmHg) | Time since surgery<br>(months) |
|---|---|---|---|---|---|
| *Controls* |  |  |  |  |  |
| C1 | 25/2/12 | 68.3 | 0.56 | 4 | – |
| C2 | 19/9/15 | 35.33 | 0.31 | 8 | – |
| C3 | 20/12/17 | 68.2 | 0.64 | 7 | – |
| *Fontan* |  |  |  |  |  |
| F1<sup>*b*</sup> | 19/14/16 | 2.43 / 0.90 / 96.83 | 0.65 | 4 | 15 |
| F2<sup>*b*</sup> | 14/9/11 | 15.34 / 2.29 / 38.83 | 0.44 | 5 | 17 |
| F3<sup>*a*</sup> | 18/16/17 | 10.96 / 2.50 / 37.33 | 0.54 | 7 | 17 |

<sup>*a*</sup>Single-stage Fontan. <sup>*b*</sup>Staged Fontan.

**Figure 1:**
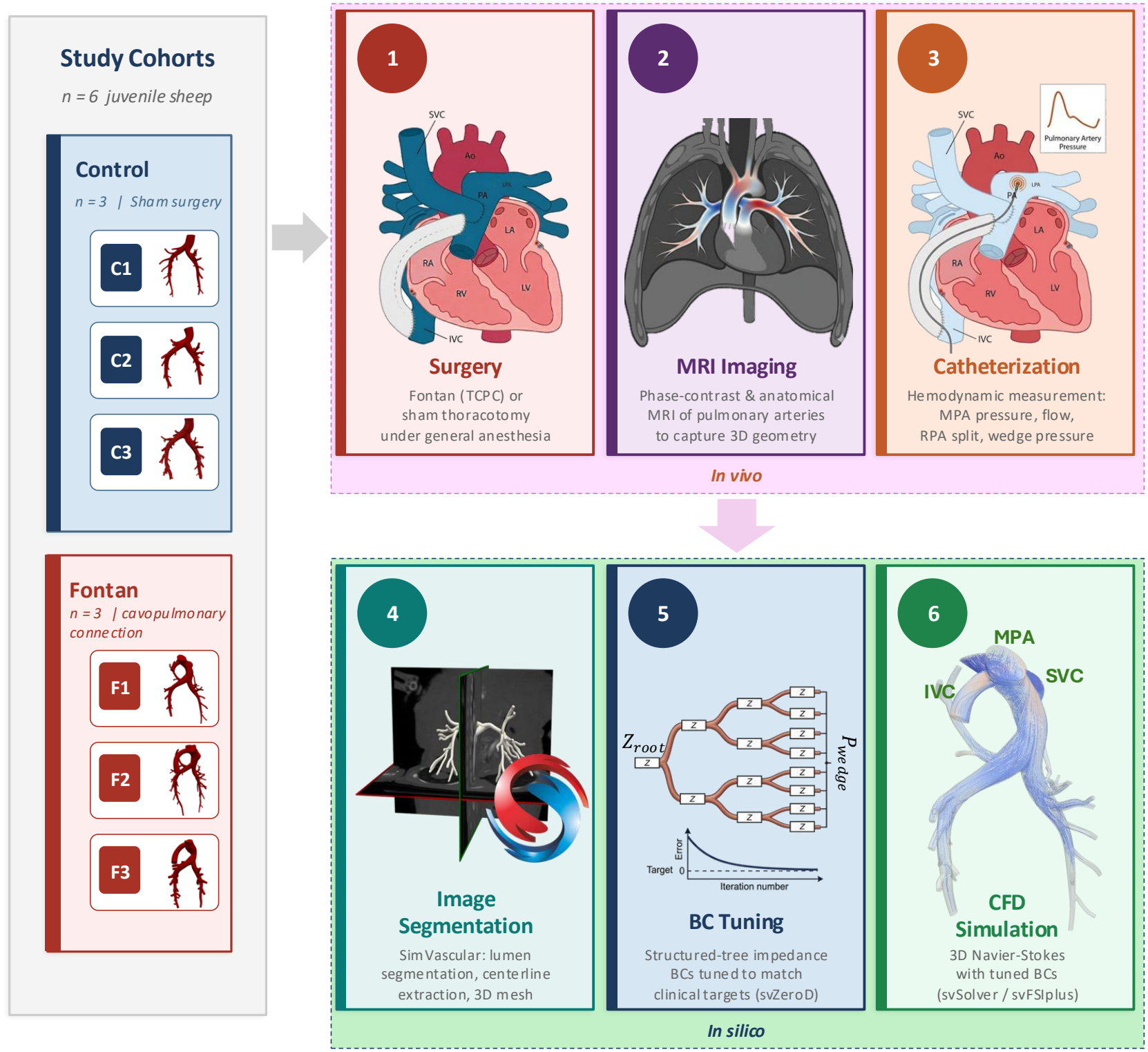
Study design overview. Six juvenile sheep were divided into control and Fontan cohorts. Following surgery and recovery, each animal underwent MRI acquisition, catheterization, image-based model generation, boundary-condition tuning, and three-dimensional CFD simulation.

### 2.2 Ovine Model of Fontan Circulation

The Institutional Animal Care and Use Committee at the Abigail Wexner Research Institute approved the use of animals for this experiment (AR20-00121; January 11, 2021). All animals received humane care in compliance with the Guide for the Care and Use of Laboratory Animals published by the National Institutes of Health [25]. Research was conducted at a US Department of Agriculture-licensed and Association for Assessment and Accreditation of Laboratory Animal Care (AAALAC) accredited facility.

The sheep model of Fontan circulation was developed at Nationwide Children’s Hospital. Two surgical approaches were employed across the study cohort to establish a total cavopulmonary connection in juvenile sheep with normal biventricular circulation: a single-stage technique and a staged technique. Both approaches recapitulated the hemodynamic features of Fontan physiology, which are systemic venous hypertension and decreased effective cardiac output, while enabling standardized longitudinal assessment with catheterization and MRI.

#### 2.2.1 Single-Stage Fontan

In the single-stage approach, the Glenn anastomosis and Fontan completion were performed in a single surgical procedure. The superior vena cava (SVC) was ligated distally, the right atrial end was closed, and the SVC was anastomosed to the MPA in an end-to-side fashion (bidirectional Glenn). The inferior vena cava (IVC) was then connected to the MPA using an expanded polytetrafluoroethylene (ePTFE) extracardiac conduit (modified extracardiac Fontan), completing the total cavopulmonary connection in a single operative session. This approach established systemic venous hypertension and passive pulmonary flow, simulating the characteristic hemodynamic features of the Fontan state. The right ventricle remained in continuity with the MPA via coronary sinus return, introducing a small degree of residual pulsatility into the pulmonary vasculature.

#### 2.2.2 Staged Fontan

In the staged approach, the total cavopulmonary connection was established across two separate surgical procedures. In the first stage, the IVC was connected to the MPA via an ePTFE extracardiac conduit (Fontan completion). Following an interval recovery period, the second stage anastomosed the SVC to the pulmonary artery in an end-to-side fashion (bidirectional Glenn), completing the total cavopulmonary connection. In this sequence, Fontan completion preceded Glenn anastomosis, which was distinct from the conventional clinical staged palliation order used in human patients.

### 2.3 Model Generation and CFD Simulation

Animal-specific 3D models were generated using `SimVascular`, an open-source software package providing a pipeline from medical imaging to CFD simulation [26]. Briefly, pathlines were manually generated in imported MRI images along the pulmonary arteries, superior vena cava, and inferior vena cava. Segmental pulmonary arteries were added up to the sub-segmental pulmonary arteries, which were unable to be segmented due to insufficient imaging resolution. 3D meshes of the subject-specific models were generated using MeshSim (Simmetrix, Inc.) with a maximum edge length of 0.06 cm for all subjects except for F3, which was meshed with a maximum edge length of 0.08 cm. A three-layer boundary mesh with a scaling factor of 0.5 was generated near the vessel wall [27]. 3D incompressible Navier–Stokes equations were solved numerically using the finite element method on the 3D mesh with SimVascular’s `svMultiPhysics` solver. Simulations were run on the Sherlock high-performance computing cluster, using 3–4 nodes with 24 processors per node. Inlet flow and outlet impedance boundary conditions were connected to `svMultiPhysics` using the open-source blood flow reduced-order modeling software `svZeroDSolver` [28].

### 2.4 Boundary Conditions

Inflow boundary conditions (BCs) were assigned at the IVC, SVC and right ventricular outflow tract (RVOT) based on the 4D flow MRI results taken at the approximate location corresponding to the 3D model inlet boundaries. Flows from the IVC and SVC were each assumed to be steady, while RVOT flow was prescribed as pulsatile. Pulsatile flow waveforms were derived from healthy human patient measurements rescaled to match the measured mean flow from the RVOT in the sheep (Figure S1).

Outflow boundary conditions were assigned using a synthetic, reduced-order model of the distal vasculature. Structured trees have been used extensively in the systemic and pulmonary circulations to model the microvasculature [20, 29]. Thus, we implemented a compatible structured-tree boundary condition in the new open-source `svZeroDTrees` software package. This implementation in Python was verified against the original Fortran code of Mette Olufsen [20]. The `svZeroDTrees` implementation in Python allows for a more object-oriented approach, enabling granular analysis of hemodynamics within the tree and efficient tree parameter estimation to identify the optimal outlet impedance. A critical aspect of this new formulation was integration with the svMultiPhysics solver package for 3D simulation.

As in previous implementations, the structured tree consisted of bifurcating vessels, where, for a root diameter *d*_root_, the left and right daughter-vessel diameters were scaled by asymmetric factors *α* and *β*, with *α, β <* 1. In general, *α > β* and so the tree was asymmetric. The parameters *α* and *β* were computed from a diameter tapering factor *ξ* and asymmetry parameter *η* and were constrained by

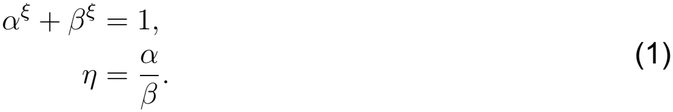

Branching of scaled vessels continued recursively until the vessel diameter crossed a minimum diameter *d*_min_ = 0.01 cm. Trees were truncated at 100,000 vessels, with 9 of 12 trees receiving truncation. DC resistance and |*Z*(*ω*) | changed by less than 7% when more vessels were added (Figure S9). Vessel length was determined by a fixed length-to-radius ratio *l*_rr_ = 10.0. Compliance of individual vessels in the tree was computed as

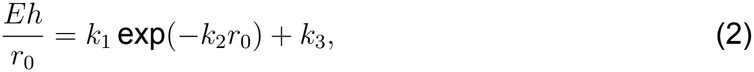

where *r*_0_ was the radius of the vessel in the tree, *k*_1_ was fixed at 19992500 g/cm/s^2^, *k*_3_ was fixed at 0 g/cm/s^2^ and *k*_2_ was optimized to capture the overall compliance of the tree. Therefore, we parametrized the tree by fixed parameters *d*_root_, *d*_min_, *l*_rr_ and tuned parameters *ξ, η, k*_2_. To determine the impedance at the root vessel of the outlet structured tree, we assumed that the flow was periodic and viscous-dominated. The momentum equation could then be linearized, yielding a frequency-dependent pressure-flow relationship. Impedance *Z*(0, *ω*) was computed recursively in the manner described by Olufsen [20]. *Z*(0, *ω*) was converted to the time domain using the inverse Fourier transform, yielding *Z*(0, *t*). To determine the pressure *P*_*n*_(*t*) at outlet boundary *n* and time *t* in the 3D model, *Z*_*n*_(0, *t*) was convolved with the solution for flow over the previous period. This was discretized as follows:

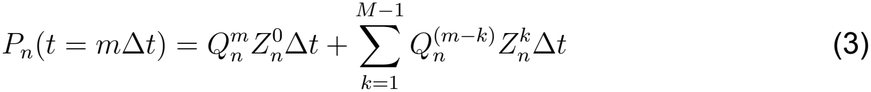

where *M* was the integer number of time steps for each cardiac period in the simulation.

### 2.5 Boundary Condition Tuning

To ensure simulation accuracy, boundary conditions were tuned to match pressure measurements from MPA catheterization and left/right lung flow split as measured by 4D flow MRI measurements. Each iteration of boundary condition tuning described in Figure 2 consisted of the following steps:

**Figure 2:**
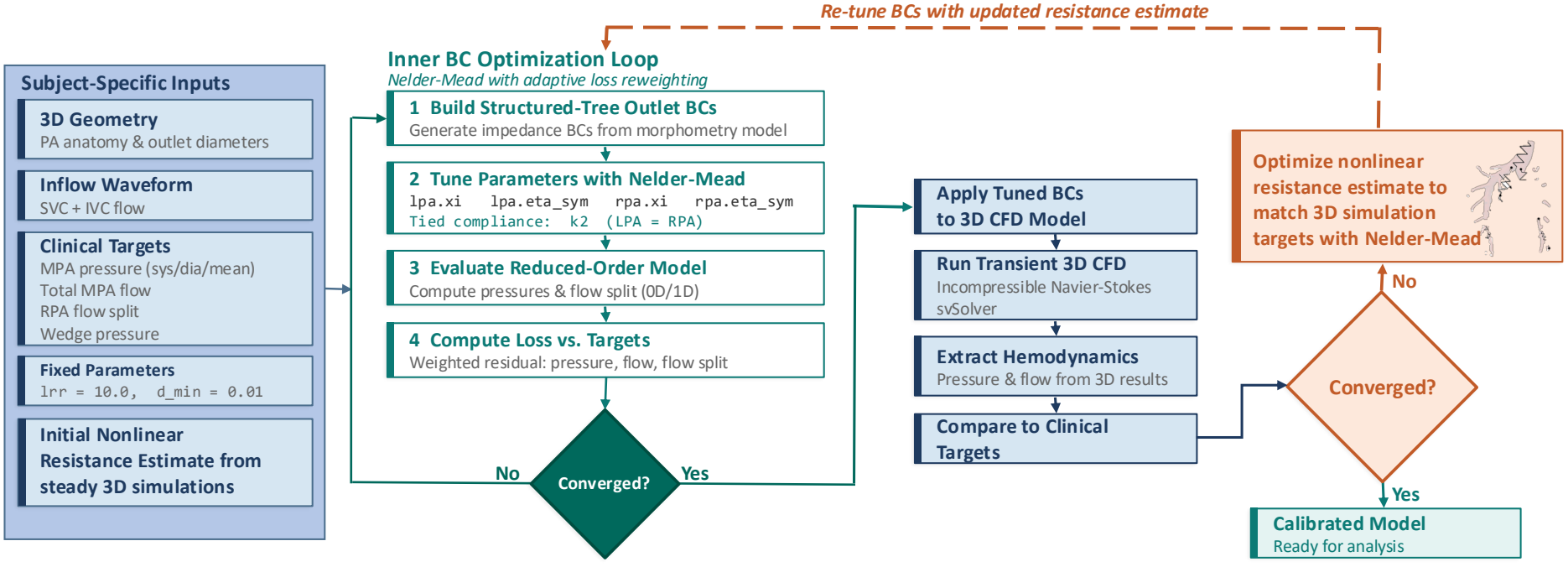
Boundary-condition tuning workflow. Subject-specific inputs define an inner optimization loop in which structured-tree outlet boundary conditions are tuned with Nelder–Mead to match clinical pressure and flow-split targets in a reduced-order model. The tuned boundary conditions are then applied to the three-dimensional CFD model, and the nonlinear resistance estimate is updated until agreement with the clinical targets is achieved.

#### 2.5.1 Initial Guess 0D Surrogate Generation

To account for nonlinear pressure drop across the many bifurcations in the 3D model of the pulmonary arteries, a simplified zero-dimensional (0D) surrogate was generated for each iteration of tuning for the outer loop. For the first iteration of tuning, steady-flow simulations were run with the 3D geometry at peak, trough and mean flow rates. Using Poiseuille assumptions for hydraulic resistance, we knew that pressure drop Δ*P* across a vessel scales proportionally to the flow and resistance *R* according to

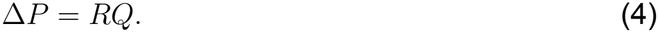

However, we have previously shown that there is a nonlinear relationship between Δ*P* and *Q* in the proximal pulmonary arteries [30]. Therefore, resistance had to be calculated as a function of steady flow. Poiseuille resistances at systolic, diastolic, and mean flows for both the left (*R*_sys,LPA_, *R*_dia,LPA_, *R*_mean,LPA_) and right (*R*_sys,RPA_, *R*_dia,RPA_, *R*_mean,RPA_) lungs were calculated. A line was fit through these resistances and their corresponding flow values to yield a relationship

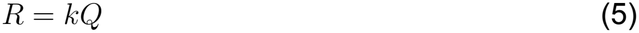

Substituting Eq. (5) into Eq. (4), we obtained

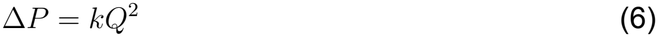

yielding nonlinear resistance coefficients *k*_LPA_ and *k*_RPA_ which were used to generate a computationally efficient 0D surrogate of the proximal pulmonary arteries. Given that we represented the left and right lung vasculatures with single nonlinear resistances, we assumed one structured-tree boundary condition could represent the mean microvascular parameters for each side. This significantly reduced the degrees of freedom in the optimization and allowed for efficient, stable boundary condition tuning. MPA resistance was assumed to be negligible. Because the reduced-order pulmonary model contained 2 outlets, representing the mean diameter of LPA and RPA, out of a maximum *n*_outlets_, and the structured-tree dimensions were dependent on the magnitude of the flow simulated through the tree, the inflow to the 2-outlet reduced-order pulmonary model was scaled down by *n*_outlets_/2 such that the outlet trees in the reduced-order pulmonary model experienced flow magnitude approximating the average outlet flow value for LPA and RPA from the 3D model.

For tuning iterations 2 and onward, a linear resistor *R* and inductor *L* were added in series with the nonlinear resistor for the LPA and RPA segments, to better capture the nonlinear hemodynamics in the pulmonary arteries. This resistor–resistor–inductor (RRI) model has been shown to be effective in approximating flow and pressure through bifurcations and so we tuned the RRI parameters to match the pressure and flow result from the 3D model [31]. The pressure relation with respect to flow in this model became

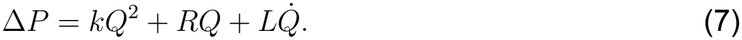

#### 2.5.2 Structured-Tree Parameter Estimation

For the left and right structured trees, *k*_2_, *ξ* and *η* parameters were varied using a Nelder–Mead gradient-free optimization [32] to minimize a weighted objective function based on normalized pressure and flow-split residuals,

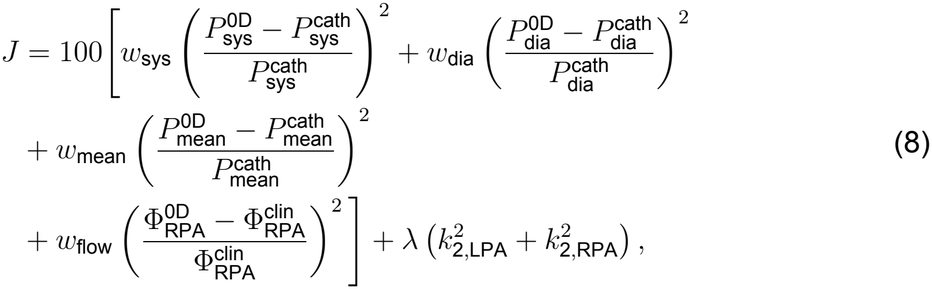

where 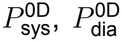, and 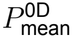 denoted the 0D surrogate MPA pressures, 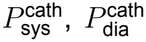, and 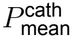 denoted the catheter MPA pressures, 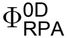 and 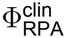 denoted the RPA flow split (the fraction of MPA flow entering the RPA) from the 0D surrogate and from 4D flow MRI, respectively, and *w*_sys_ = 1.5, *w*_dia_ = 1.0, *w*_mean_ = 1.2, and *w*_flow_ = 1.0 were the initial weights in the standard case. If the measured diastolic MPA pressure was less than the wedge pressure, the diastolic term was omitted by setting *w*_dia_ = 0, and the remaining systolic and mean pressure weights were set to 1.0. The final term was used for modest *L*_2_ regularization on the compliance parameter with *λ* = 10^−3^.

For each model evaluation during the optimization, structured trees for the left and right lungs were constructed from the current parameter guess. The impedance for each tree was then computed and prescribed at the outlet of the left and right nonlinear resistors for each lung. The solution for pressure and flow in this 0D surrogate model was computed, and the MPA systolic, diastolic, and mean pressures together with the RPA flow split were compared with the clinical measurements. The Nelder–Mead optimizer was run until the loss function changed by less than 10^−4^ or 200 iterations were computed. In the implementation, these residual components were adaptively reweighted between repeated optimizer runs to emphasize the largest remaining mismatch. If 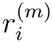 denotes the term of *J* for component *i* ∈ *{*sys, dia, mean, flow}, evaluated with its initial weight, after optimization run *m*, the weight update is

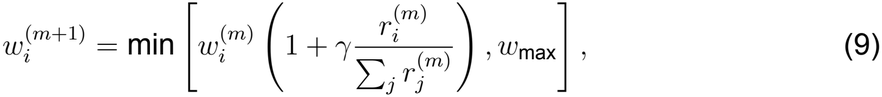

where the sum in the denominator runs over all terms of *J*, including the regularization term, which was not itself reweighted; *γ* = 5 is the penalty-growth factor; and *w*_max_ = 10^6^ is the upper bound on the adaptive weights. After the weights were updated, the Nelder–Mead optimization was re-run until convergence or the maximum number of iterations was reached. A run whose unweighted loss exceeded the best previous value was rejected, and the next run restarted from the best parameters found so far; the weights were still updated after a rejected run, using the residuals from that run. This continued until the unweighted loss (*J* evaluated with the initial weights) was less than 10^−5^ or the maximum number of runs was completed. In practice this maximum was always reached. Due to a software update between calibration runs, the maximum was 10 runs for control subjects and 5 for Fontan subjects. Five-run results in controls differed from the reported result by at most 0.2 mmHg and 0.002 in RPA flow split.

#### 2.5.3 3D Simulation

After optimization of the boundary conditions in the 0D domain, structured-tree impedance spectra were mapped to the 3D model. The parameters for both left and right lung trees were mapped uniformly to the outlets of the 3D model depending on whether the outlet was located on the LPA or RPA. The optimized impedances from the LPA and RPA sides of the 0D surrogate were applied to all LPA and RPA outlets of the 3D model, respectively. After initial trials with varying impedance according to diameter of the 3D outlet, we chose a uniform distribution due to divergent simulation results with highly varying values of the impedance BCs. We coupled the 3D simulation to the boundary conditions with semi-implicit coupling to `svZeroDSolver`, with coupled Neumann boundary conditions prescribed at all inlet and outlet surfaces and a zero-velocity Dirichlet condition at the vessel wall [28]. Blood was modeled as an incompressible Newtonian fluid with density 1.06 g/cm^3^ and constant viscosity 0.04 Poise. All simulations used Δ*t* = 5 *×* 10^−4^ s and generalized-*α* time integration with a spectral radius of 0.5. All cases were run for at least 4000 time steps (2.0 s total simulated time). The coupled nonlinear solve used 3–10 iterations per time step with a tolerance of 10^−3^ and backflow stabilization coefficient 0.2. The Navier-Stokes linear system was solved with the `fsils` preconditioner using up to 10 linear iterations, 3 GM iterations, 500 CG iterations, a Krylov space dimension of 50, and solver tolerances of 10^−3^ [33, 34]. Velocity, pressure, traction, wall shear stress, vorticity, and divergence were written every 20 time steps. 3D CFD simulations were performed with `svMultiPhysics` [35] with 3–4 nodes with 24 MPI tasks/node on 16 GB of RAM/node. Computations were completed on the Sherlock cluster located at Stanford University.

After a 3D simulation was completed for a tuning iteration, the MPA systolic, diastolic, and mean pressures as well as the RPA flow split were computed from the 3D model and compared against clinical measurements. If these values did not match the clinical targets within 10%, the simplified nonlinear 0D representation of the LPA and RPA was updated by tuning nonlinear resistance *k*, linear resistance *R* and inductance *L* values for reduced-order representation of the left and right lung to match the 3D simulation results for MPA systolic, diastolic and mean pressure, and RPA flow split, as this RRI model has been shown to approximate flow through bifurcations well [31]. The outlet boundary conditions attached to the 0D surrogate were then re-optimized using the structured-tree parameter estimation method described above. Models required 3–5 iterations of the entire 0D–3D optimization loop to match the clinical targets within 10%.

### 2.5.4 LPN Simulation of Animal-Specific Microvascular Hemodynamics

To model microvascular hemodynamics, we solved a reduced-order flow model on a discretized lumped-parameter network (LPN) representation of the structured-tree boundary condition. In contrast to approaches that use the structured tree solely to compute a root impedance at the outlet, this formulation explicitly resolved the governing equations within each vessel element of the tree. The LPN tree structure was determined based on the optimized parameters of the subject-specific outflow boundary conditions, with compliance computed from equation 2. Outlet-specific outflow results from the 3D CFD simulation were prescribed as the inflow boundary condition to the corresponding structured tree.

Animal-specific capillary wedge pressure was prescribed as the terminal boundary condition for the structured tree. The open-source `svZeroDSolver` package was used to run these simulations [28]. Internally, `svZeroDSolver` assembles the LPN from JSON-defined 0D blocks and nodes and advances the system with a generalized-*α* time integrator using Newton–Raphson iterations and sparse linear solves at each time step. For these simulations, blood density was set to 1.06 g/cm^3^ and viscosity to 0.04 Poise, and 500 timesteps per cycle were computed. Fontan trees were run for 5 cycles and control trees were run for 10–80 cycles depending on tree compliance to ensure that the periodic results converged.

### 2.6 Statistical Analysis

Statistical comparisons between groups were performed using Student’s *t*-test. A *p*-value of *<* 0.05 was considered statistically significant.

## 3. Results

### 3.1 Hemodynamics of Ovine Fontan Model

Kelly et al. reported mean pulmonary artery pressures of 15–20 mmHg in sheep undergoing the Fontan operation, which is considered “poor” Fontan hemodynamics compared to human Fontan patients [24]. It should be noted that there is slight pulsatility in the pulmonary artery pressure compared to human patients as the RVOT remains connected and introduces a pulse pressure of approximately 2–5 mmHg in the pulmonary arteries (Table 1).

### 3.2 Boundary Condition Calibration

Boundary condition tuning produces strong agreement between simulated and measured hemodynamics (Figure 3a). An initial guess of LPN parameters for the 3D pulmonary geometry is formed based on the pressure drop at systolic, mean, and diastolic flow to allow for efficient boundary condition tuning. Parameters for the structured tree used as the outflow boundary conditions are optimized to match measured systolic, diastolic, and mean pressures, as well as mean RPA flow split. Optimized parameters using only the initial LPN guess for the 3D model do not yield strong agreement between simulated hemodynamics and clinical targets (Figure 3a). Therefore, a multi-stage tuning loop is employed to ensure better agreement between simulation and measurement. After 3–5 iterations of tuning for each subject, significant improvement in agreement between measured and simulated hemodynamics is achieved, with root-mean-square error (RMSE) for all subjects ≤ 2.19 mmHg (Table 2). Interestingly, the BC tuning tends to underestimate mean pressure; however, all tuned sheep simulations yield a mean pressure within 2 mmHg of the catheter measurement (Figure 3b). In contrast, the tuned simulations tend to modestly overestimate pulse pressure (Figure 3c). As expected, there is a noticeable decrease in pulse pressure among Fontan animals compared to controls, in agreement with expected trends in Fontan physiology. Across all cases, CFD agreed with MRI with a mean absolute difference of 2.45 percentage points in RPA flow split with a mean bias of −0.45 percentage points (Figure 3d).

**Table 2:** Per-subject pressure RMSE before and after tuning, computed against the catheter-derived systolic, diastolic, and mean MPA pressures. RMSE values are reported in mmHg.

| Sheep ID | Pre-tuned RMSE | Post-tuned RMSE | Improvement |
|---|---|---|---|
| C1 | 20.32 | 0.92 | 19.40 |
| C2 | 7.69 | 0.76 | 6.93 |
| C3 | 16.76 | 1.80 | 14.96 |
| F1 | 14.55 | 0.85 | 13.70 |
| F2 | 10.88 | 0.77 | 10.11 |
| F3 | 8.90 | 2.19 | 6.70 |
| Control mean | 14.92 | 1.16 | 13.76 |
| Fontan mean | 11.44 | 1.27 | 10.17 |
| Overall mean | 13.18 | 1.22 | 11.97 |

**Figure 3:**
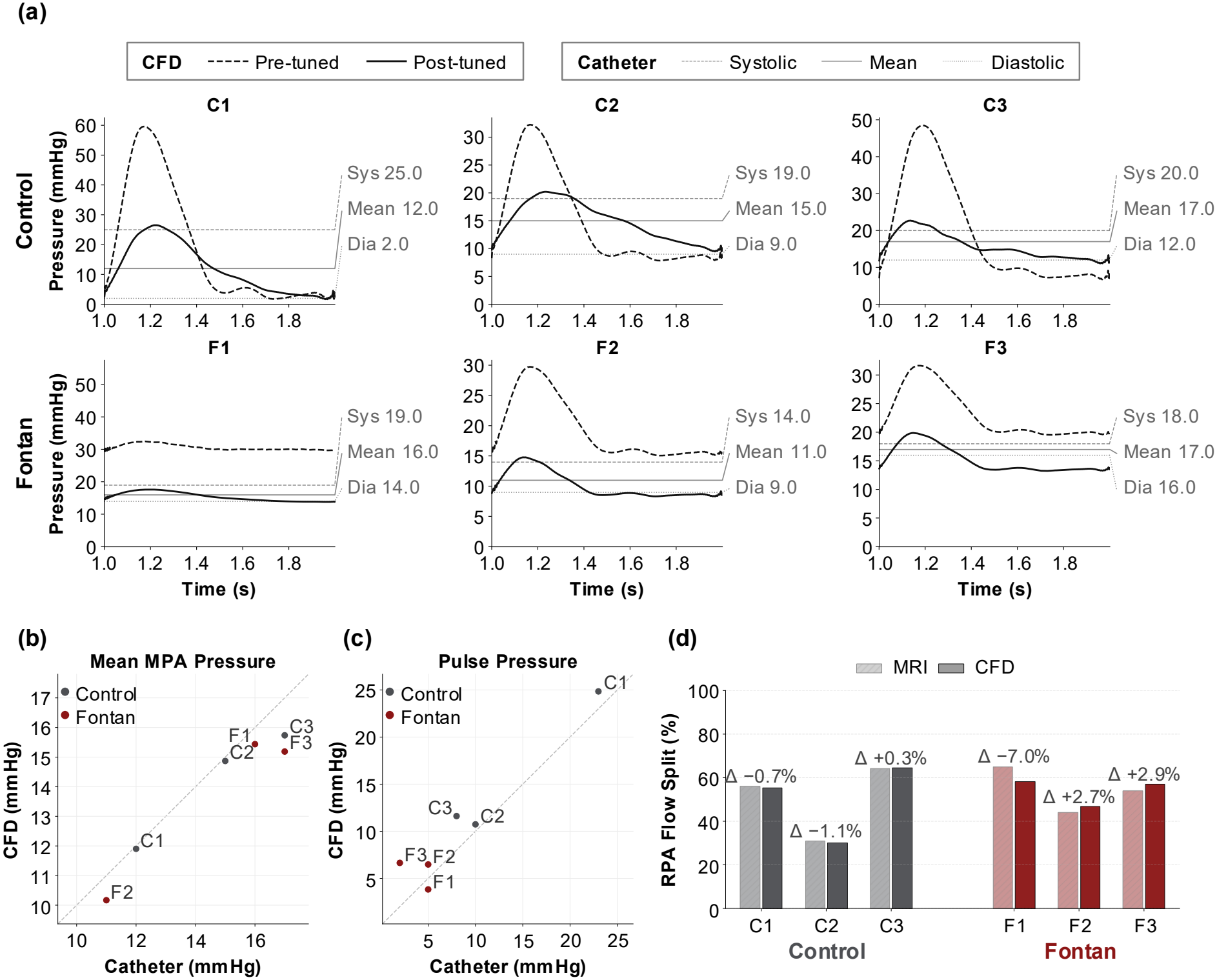
Comparison of 3D CFD hemodynamics with subject-specific measurements of MPA pressure and flow split. (a) Pressure waveform comparison of simulations pre-tuning and post-tuning. Systolic, diastolic and mean pressure denoted as horizontal lines. (b) mean MPA pressure from CFD plotted against mean pressure measured by catheter. (c) pulse pressure (systolic – diastolic) from CFD plotted against catheter measurement. (d) RPA flow split from CFD compared to measurement from 4D flow MRI.

### 3.3 Tuned Boundary Condition Parameter Comparison

No significant difference is observed in mean outlet diameter of the 3D pulmonary model between groups (Figure 4a). This mean outlet diameter is used as the root diameter for the subject-specific structured-tree boundary conditions, which are tuned to match clinical measurements of pulmonary pressure and flow by optimizing several key parameters: compliance (*k*_2_), diameter tapering factor *ξ*, and tree symmetry *η*. Notably, the compliance parameter is markedly decreased in Fontan animals (Figure 4b), which represents an increase in microvascular stiffening. To aid interpretation of this optimized parameter, the corresponding radius-dependent wall stiffness, *Eh*/*r*_0_, and compliance per unit vessel length are shown across the radius range of each structured tree (Figure S2). Fontan structured trees exhibit consistently elevated wall stiffness and reduced compliance relative to controls across overlapping vessel radii, indicating that the optimized decrease in compliance parameter corresponds to a mechanically stiffer distal vascular bed. Microvascular vessel diameter tapering is largely similar across the control and Fontan groups. While tree symmetry for the left lung is consistent across subjects, all Fontan subjects demonstrate a more symmetric right pulmonary tree than control animals (Figure 4d), suggesting a trend toward a difference in morphometry.

**Figure 4:**
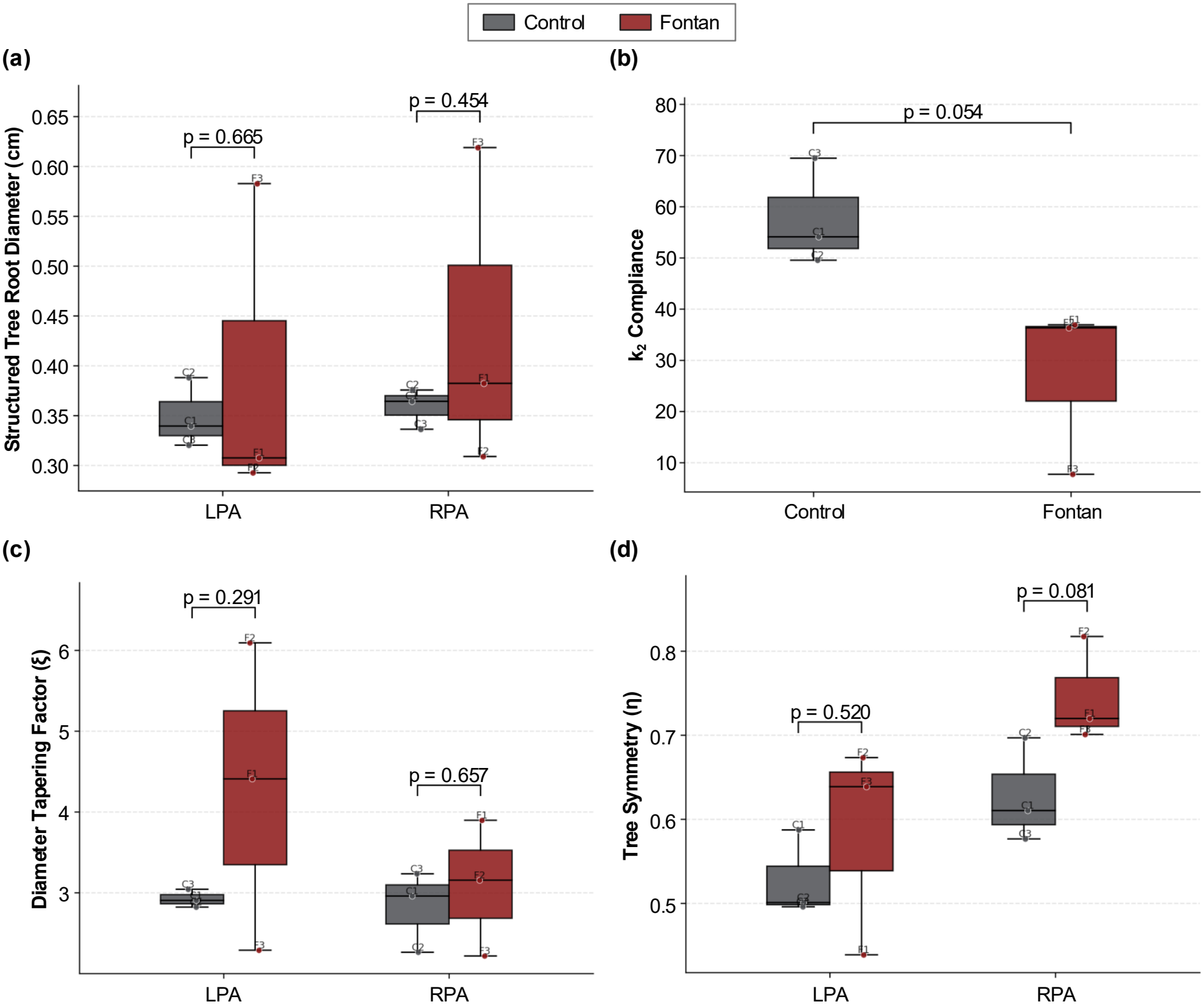
Population comparison of boundary condition parameters. (a) Mean outlet diameter of the 3D model, used as the structured-tree root diameter (cm). (b) Compliance parameter *k*_2_ from Eq. (2), *Eh*/*r*_0_ = *k*_1_ exp( −*k*_2_*r*_0_) + *k*_3_; lower *k*_2_ corresponds to stiffer vessels. (c) Diameter tapering factor (*ξ*). (d) Tree symmetry (*η*).

### 3.4 Pressure and Flow Environment

3D CFD simulations are run for each subject using the tuned boundary conditions. Only the median subjects (C1 and F2) are presented for visual clarity, with full visualizations available in the supplement (Figures S3–S6). Figure 5 shows the maximum pressure through the cardiac cycle at each point in the 3D model. Control subjects experience much higher peak pressures along the entire 3D domain compared with Fontan cases, with a nearly homogeneous distribution of pressure indicating modest proximal resistance (Figure 5a). However, spatial differences in vorticity are observed in the MPA, where elevated values are observed for the Fontan subjects due to the competing inflows from the IVC, SVC, and a very small contribution from the right ventricle (Figure 5b). Despite greater peak flow magnitudes, control subjects demonstrate less vorticity. This relative increase in disturbed flow is consistent across the Fontan cohort (Figure 5c).

**Figure 5:**
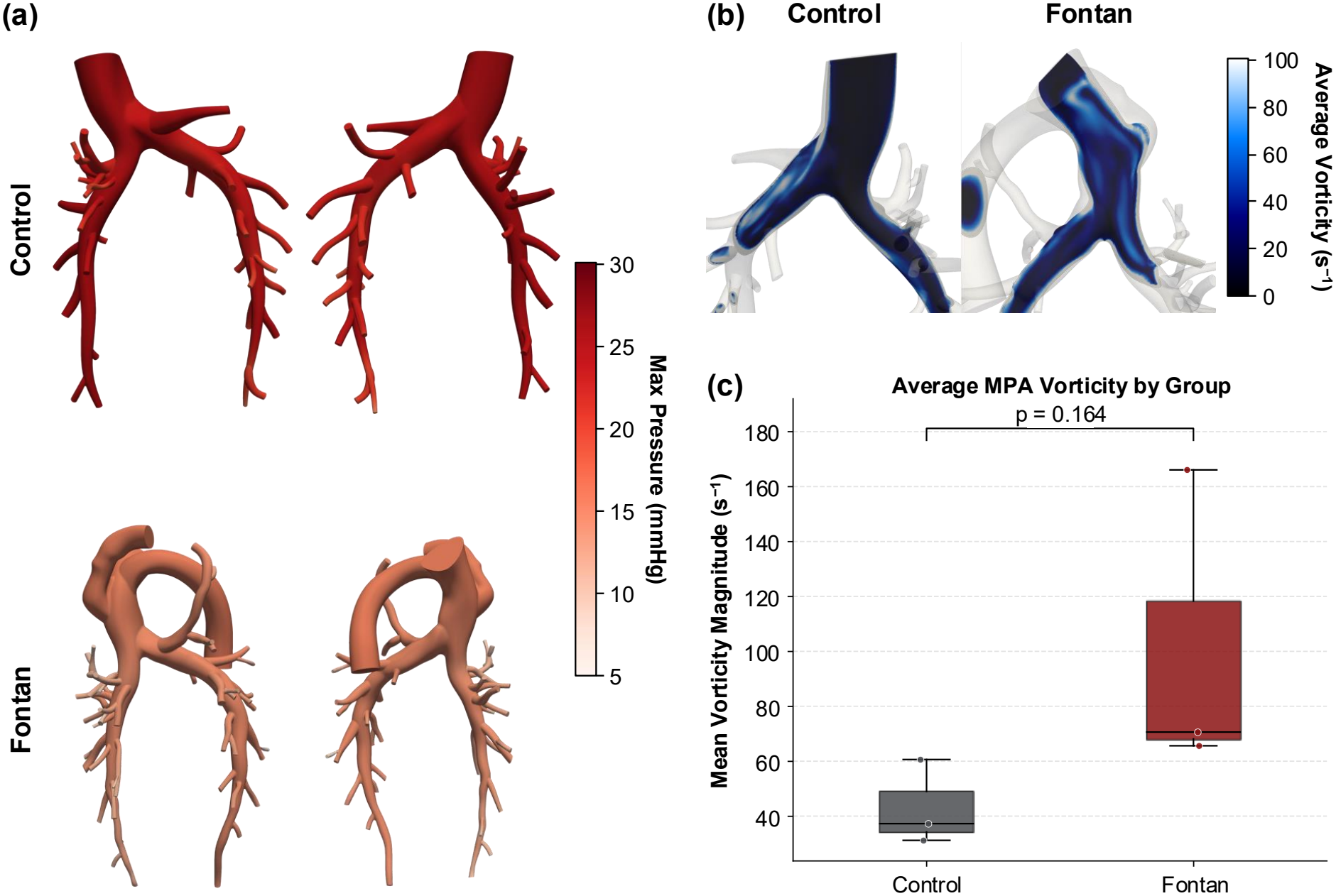
Pressure and vorticity results from 3D CFD simulations of pulmonary arteries for sheep C1 and F2. (a) surface plots of maximum pressure results at each mesh element. (b) Slice of mean vorticity in the MPA. (c) Cohort comparison of mean vorticity in the MPA region of the sheep.

### 3.5 Shear Stress Environment

Next, we investigate the shear environment in the pulmonary arteries of the sheep. Oscillatory shear index (OSI) appears elevated in control sheep compared to Fontan sheep, which is expected due to the increased pulsatility of the inflow (Figure 6a). Small regions of elevated OSI are observed in the MPA of the Fontan sheep near the conduit connection, which follows from the observed increase in flow disturbance due to competing flow connections. Time-averaged wall shear stress (TAWSS) is elevated for the control sheep compared to Fontan sheep F2 and F3 (Figure 6b). Sheep F1 had elevated IVC flow, and therefore TAWSS is higher for this sheep compared to the controls (Figure S6), suggesting that the shear environment in Fontan sheep is driven by venous flow and therefore ventricular output. Cohort-level analysis reveals a robust increase in OSI among the control sheep, while this TAWSS trend is less certain (Figures 6c,d).

**Figure 6:**
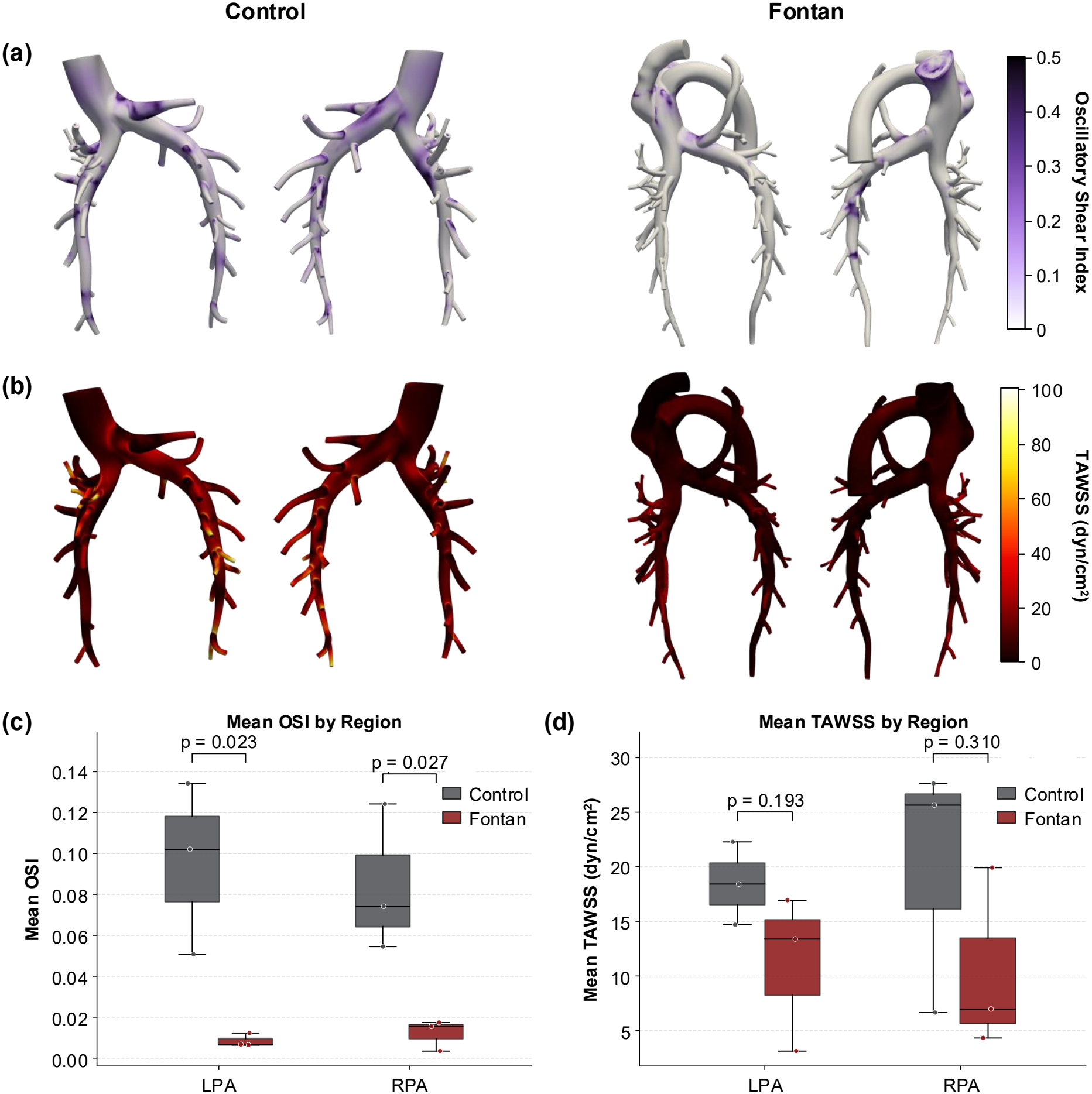
Shear stress results from 3D CFD simulation of pulmonary arteries for sheep C1 and F2. (a) Oscillatory shear index (OSI) surface plots. (b) Time-averaged wall shear stress (TAWSS) surface plots. Cohort comparison plots of mean OSI (c) and TAWSS (d) from 3D CFD simulations.

### 3.6 Simulated Microvascular Hemodynamics

We run a 0D LPN simulation within our optimized structured trees to compare microvascular hemodynamics at a more granular level. Subject-specific structured trees span 16–32 generations. In Figure 7, median and interquartile range (IQR) hemodynamics are plotted against normalized tree depth to allow for uniform comparison. Flow decreases exponentially throughout the tree for both control and Fontan sheep, and pressure falls by a similar fraction from root to periphery in both groups (≈ 40%). Distal vascular pressure remains elevated in the control sheep.

**Figure 7:**
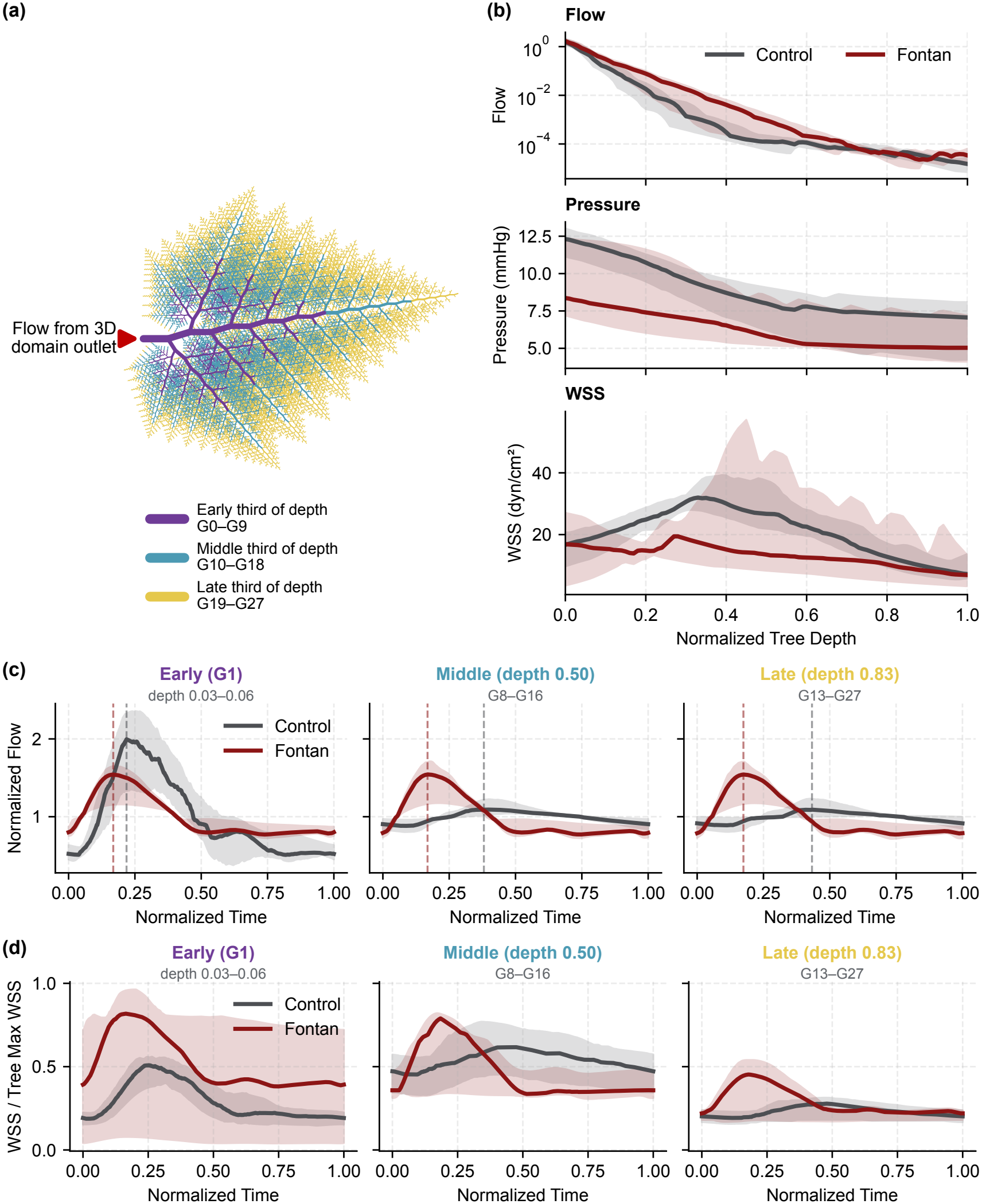
Hemodynamic metrics from the structured-tree LPN simulations. (a) Structured tree for the C1 LPA (28 generations), colored by early (G0–G9), middle (G10–G18), and late (G19–G27) thirds of tree depth. (b) Flow, pressure, and wall shear stress (WSS) versus normalized tree depth for control (gray) and Fontan (red) groups. (c) Flow normalized by its cycle mean, and (d) WSS normalized by each tree’s maximum, at G1 and at each tree’s generation nearest normalized depth 0.5 and 0.83. Dashed lines mark the time of peak median flow. For each outlet tree, values are the median over the vessels in a generation; lines show the median and shading the IQR across outlet trees (105 control, 103 Fontan). Trees were capped at 100,000 vessels.

Notably, shear stress peaks near depth 0.3 in the control group median. This trend is not observed in the Fontan sheep. F1 and F2 have monotonically decreasing WSS from the root, a trend which is also visible in the median (Figure 7b). Control data reveal a consistent trend with a small IQR when WSS is normalized, while Fontan sheep have a large variance but a clearly defined downward trend in WSS throughout the trees (Figure S7). Median and IQR flow hemodynamics are plotted for generation 1 as well as selected generations closest to a relative depth of 0.5 and 0.83 for all sheep pooled together. These depths are selected to represent the early, middle, and late generations of the populations (Figure 7a). Pulse wave velocity is lower in control sheep, as evidenced by the temporal differences in peak flow between early and late generations. Flow pulsatility amongst controls is strongly damped in the early generations of the tree (Figure 7c). A modest increase in peak wall shear stress is observed in the middle generations of control sheep compared to early generations (Figure 7d). We investigate the steady impedance (*Z*_0_) compared to the first-harmonic impedance at heart-rate frequency (*Z*_1_) in Figure S8. The steady impedance in control subjects is markedly decreased compared to Fontan subjects, as is the ratio of *Z*_1_ to *Z*_0_.

Both 3D CFD and reduced-order microvascular hemodynamics reveal an altered flow and shear environment in the Fontan subjects in response to decreased pulsatility. Pronounced differences exist throughout the pulmonary tree, from the MPA to the pre-capillary arterioles.

## 4 Discussion

Pulmonary vascular remodeling in the Fontan circulation is an area of increasing importance to understanding long-term outcomes for single-ventricle patients. With known alterations to hemodynamics in the pulmonary arteries, there is a need for tools to quantify their effects. In this study, we developed a subject-specific multiscale modeling framework to characterize pulmonary hemodynamics and used data available clinically from a chronic ovine Fontan model to extract metrics of interest that quantified differences in the mechanobiological environment. With our impedance BC implementation, we found that the coupled 3D–0D framework reproduced subject-specific pressure and flow targets with good agreement after iterative optimization (Figure 3). In examining the CFD-derived hemodynamics from the Fontan animals in our cohort, simulations exhibited markedly damped pulsatility and an altered proximal flow environment (Figures 5, 6). From the material parameters of our tuned structured-tree models, we found evidence of increased distal pulmonary vascular stiffness (Figure 4). Taken together, these results support the utility of our modeling approach to quantifying differences in hemodynamics for the Fontan circulation and identifying markers associated with disease progression.

To develop our models, we focused on *in vivo* data that is commonly available for patients with the Fontan circulation. From this limited data, we built a model that included useful quantification of distal vascular function through implementation of BCs dependent on structured trees. Prior computational studies in Fontan physiology have shown the value of subject-specific CFD for evaluating connection-level energetics, hepatic flow distribution, and surgical design [16–19]. Here, iterative tuning against catheter-derived pressure measurements and MRI-derived flow data yielded close agreement across the cohort, supporting the use of the framework as a mechanistic tool in this experimental setting. The few residual mismatches, including modest error in flow split for subject F1 and pulse pressure for subject F3, are reasonable in the context of image-based model construction and sparse hemodynamic calibration targets, and do not alter the dominant group-level trends (Figure 3).

In the proximal vascular bed identifiable from clinical imaging, the Fontan animals demonstrated the expected reduction in pulmonary pressure and flow pulsatility due to the prescribed inflow characteristics. However, several metrics were derived that showed key differences beyond the associated pressure changes. The Fontan circulation in our animal model was also associated with altered flow organization, vorticity, and wall shear stress metrics in the proximal MPA, indicating that the pulmonary arteries are exposed to a distinct biomechanical environment under chronic changes to inflow pulsatility (Figures 5, 6). This observation is consistent with long-standing interest in Fontan connection hemodynamics and with prior studies showing that altered flow patterns and shear transmission are important features of the TCPC and proximal pulmonary arteries [11, 12, 18]. Here, we showed that our animal model similarly includes these biomechanical changes and that CFD provides a straightforward method for quantifying these differences.

A distinctive contribution of this work is the inclusion of impedance BCs dependent on structured trees that have not been previously used in this context. Because hemodynamics can be evaluated throughout these vascular trees at different spatial locations, the model allows direct interrogation of how pressure, flow, waveform timing, and wall shear stress evolve from the proximal outlets toward the pre-capillary vessels. This makes it possible to examine trends in flow patterns across multiple spatial scales, moving from the conduit vessels down to the pre-capillary arterioles. In the current cohort, we found altered waveform propagation consistent with increased pulse wave velocity in the Fontan animals, and a monotonic wall shear stress decrease across generations compared to a non-monotonic wall shear stress profile in control sheep (Figure 7). Under Murray’s law, we would expect the wall shear stress to be uniform across the tree; however, physiological data points toward elevated WSS in the arterioles, a trend which is captured in our model for the control cohort [36]. The lack of this WSS elevation in Fontan sheep suggests a change in arteriole behavior due to adverse remodeling. Comparison of the steady and first-harmonic impedance values between subjects reveals a trend consistent with stiffening and increased resistance to pulsatile loading in the distal vasculature. These findings are particularly important because they identify features of distal pulmonary vascular behavior that cannot be obtained from catheterization, 4D flow MRI, or 3D CFD alone.

Beyond evaluation of hemodynamics through the distal vascular tree, estimation of constitutive parameters associated with the mechanical and morphometric behavior of the tree allowed us to examine additional factors that could indicate disease progression. Among the outlet model parameters, compliance trended lower in the Fontan group compared to the control group, while symmetry, tapering, and root diameter were comparable (Figure 4). Although these parameters should be interpreted as effective model descriptors rather than direct measurements of vessel wall material properties, the observed decrease in compliance in the Fontan cohort is consistent with the adverse pulmonary vascular remodeling reported in human Fontan patients, characterized by intimal thickening and fibromuscular proliferation with medial thinning [6, 37, 38]. Structural stiffening is also in agreement with the distal hemodynamic metrics observed across the trees, particularly the faster wave transmission and lack of damping in the Fontan models. The convergence of these independent model outputs strengthens the interpretation that chronic loss of pulsatility is associated with altered distal pulmonary vascular mechanics.

These findings are broadly consistent with the established view that the pulmonary circulation is a major determinant of long-term Fontan performance, as modest increases in pulmonary vascular resistance or stiffness can substantially impair ventricular preload and elevate systemic venous pressure [4, 5, 9, 10]. Prior clinical and experimental work has also suggested that loss of pulsatile pulmonary flow contributes to endothelial dysfunction, impaired vasoreactivity, and adverse vascular remodeling [13, 14]. The present study offers a multiscale approach that quantifies how altered hemodynamics may contribute to the development of these abnormalities. In particular, the ability to resolve generation-specific pressure, flow, and wall shear behavior across subject-specific trees spanning approximately 16–32 generations provides a mechanistic bridge between observable proximal hemodynamics and otherwise inaccessible microvascular changes.

Prior work has generally focused on proximal hemodynamics and given strong evidence of altered mechanobiological stimuli, including wall shear stress metrics and alterations to the flow field. While these effects may drive proximal vascular remodeling, most pulmonary resistance stems from the distal vascular bed. As such, quantifying distal changes to these same metrics is critical to determining the potential for clinically relevant changes in hemodynamics. For this animal model of the Fontan circulation, the pulmonary vasculature is subjected to an altered biomechanical state in which inflow pulsatility drives changes to propagation of pressure and flow waveforms into the distal vascular bed. This translates to reduced cyclic shear that may diminish endothelial-dependent vasorelaxation and shear-mediated signaling. The altered distal pressure environment suggested by the structured-tree simulations may also promote progressive maladaptation of the downstream vasculature through increased wall stresses affecting smooth muscle cell phenotypes, although the mechanisms are not well understood [13, 39]. While our work cannot directly ascribe a mechanistic cause to the distal remodeling, these tools allow for quantification of key metrics that can be evaluated experimentally for causal determination of the underlying biological processes.

For clinical translation, model-derived multiscale metrics could also be used to track pulmonary vascular remodeling over time and be used to stratify hemodynamic phenotypes associated with later Fontan dysfunction. Indeed, there are subsets of Fontan patients with abnormal pulmonary dilator function that could be examined through multiscale modeling for a less intensive method of quantifying pulmonary vascular changes. Additionally, this simulation approach could provide a platform for evaluating interventions aimed at restoring pulsatility, lowering venous pressure, or improving pulmonary vascular recruitment. This is particularly relevant to emerging pulsatile conduit strategies, including recent work from Hu et al. developing computational tools to guide the design of bio-printed pulsatile Fontan conduits [40]. More broadly, the ability to probe hemodynamics throughout the distal pulmonary tree may prove useful for assessing which classes of intervention are most likely to alter not only connection-level energetics, but also the downstream vascular environment.

The chronic ovine model enables controlled comparison between Fontan and sham-operated animals using standardized imaging and catheterization while preserving pulmonary dimensions and flow conditions that are more clinically relevant than those of small-animal models [23, 24]. Combined with the multiscale computational framework, this model provides a practical platform for generating and testing hypotheses about pulmonary vascular adaptation in Fontan physiology. Our modeling approach offers an important step towards multiscale methods for capturing long-term changes in pulmonary function.

For this study, there were a few key limitations. Due to the difficulty of the surgical creation of the Fontan circulation in a large animal model, the cohort size was necessarily small, which limits statistical power and makes the study better suited for mechanistic inference than for definitive population-level conclusions. Additionally, the ovine Fontan model does not fully reproduce the heterogeneity and long-term clinical course of human Fontan patients, which can be affected by both hemodynamic and underlying genetic factors that contribute to disease. In particular, the residual right ventricular outflow contribution in this animal model includes residual pulsatility that is not representative of all clinical Fontan anatomies.

Beyond the dataset, there were also limitations to our modeling approach. For outflow boundary conditions, the structured-tree parameters were estimated through inverse tuning to match measured hemodynamics; due to the number of parameters and measurements, they are not uniquely identifiable material measurements, but rather one of potentially many parameter sets consistent with the available measurements, and may depend on the initial guess of the optimization. Therefore, the inferred stiffness and morphologic descriptors indicate potential vascular remodeling that should be validated with long-term mechanistic studies.

Finally, the reduction in pulsatility and the between-group differences in compliance-related parameters were consistent, whereas certain flow-structure and wall-shear metrics showed subject-level variability. Notably, sheep F1 had ∼2.5*×* higher IVC flow than the other Fontan animals, resulting in unique flow and shear patterns. This outlier may have affected the observed significance of cohort-level comparisons, but also reinforces the ability of the tuning method to capture subject-specific differences that could drive varying outcomes.

Larger and longitudinal cohorts will be needed to determine whether the inferred distal hemodynamic changes progress over time and whether they correlate with independent measures of pulmonary vascular remodeling or Fontan failure. Formal sensitivity and identifiability analyses would clarify which structured-tree parameters are most reliably constrained by the available measurements. Finally, integration with histology, *ex vivo* mechanics, or targeted physiologic perturbations would help determine how closely the model-derived stiffness signatures correspond to measurable structural and functional changes in the pulmonary vasculature.

Translation to human Fontan datasets is also an important next direction. In that setting, the same framework could be used to compare patient phenotypes, evaluate surgical or device-based interventions, and determine whether model-derived distal pulmonary metrics provide information beyond standard catheterization and MRI measurements.

In summary, this study presents a subject-specific multiscale modeling framework for the chronic ovine Fontan circulation and shows that it can recover measured hemodynamics while revealing coherent differences in both proximal and distal pulmonary vascular behavior. The results support the hypothesis that Fontan physiology is associated with reduced pulsatility, altered shear and flow structure, and distal hemodynamic signatures consistent with increased effective vascular stiffness. More broadly, these findings demonstrate that structured-tree simulations can be used not only to tune physiologic outlet behavior, but also to interrogate the distal pulmonary circulation itself, providing a useful bridge between measurable proximal hemodynamics and otherwise inaccessible microvascular adaptation in the Fontan circulation.

## Statements and Declarations

### Ethics Approval

The Institutional Animal Care and Use Committee at the Abigail Wexner Research Institute approved the use of animals for this experiment (AR20-00121; January 11, 2021). All animals received humane care in compliance with the Guide for the Care and Use of Laboratory Animals published by the National Institutes of Health.

### Data Availability

The data will be made available on the Vascular Model Repository (https://www.vascularmodel.com) upon publication.

### Code Availability

Pulmonary artery segmentations and 3D models were generated using the open-source `SimVascular` software (https://simvascular.github.io). The structured-tree boundary condition implementation is available in the open-source `svZeroDTrees` package (https://github.com/ncdorn/svZeroDTrees); the version used in this study is release `sheep-fontan-paper` (commit `5455b76`; https://github.com/ncdorn/svZeroDTrees/releases/tag/sheep-fontan-paper). Reduced-order and 3D simulations used the open-source `svZeroDSolver` (https://github.com/SimVascular/svZeroDSolver) and svMultiPhysics (https://github.com/SimVascular/svMultiPhysics) packages. The version of svMultiPhysics used in this study is the Stable March 2025 Release.

### Author Contributions

N.C.D., A.L.M., J.M.S. and J.M.K. conceptualized the study. F.T. collected the experimental data, with assistance from C.D. and J.M. N.C.D. performed all simulations, analyzed the data with assistance from F.T., and wrote the manuscript. J.M.K. and C.K.B. supervised the project and the animal studies, and J.M.K., F.T., and J.M. oversaw the clinical care of the animals. A.L.M. provided mentorship throughout the project. J.M.S. supervised the project and assisted with writing the manuscript. All authors read and approved the final manuscript.

## Acknowledgments

The computing for this project was performed on the Sherlock cluster. We would like to thank Stanford University and Stanford Research Computing for providing computational resources and support that contributed to these research results. The authors thank Dr Kirstie Keller for her work assembling and leading the Additional Ventures Cures Collaborative. The authors would also like to thank Zinan Hu for her preliminary work on modeling subject F3.

