## Supplemental Figures for "Comparative CFD analysis of pulmonary hemodynamics in a sheep model of Fontan Circulation"

### Electronic Supplementary Material

*Annals of Biomedical Engineering*


Nicholas C. Dorn, Fahd Taha, Cameron DeShetler, Junya Matsuda, John Kelly, Christopher Breuer, Alison L. Marsden, Jason M. Szafron

**Corresponding author:** Nicholas C. Dorn, Department of Chemical Engineering, Stanford University, Clark Center, 318 Campus Drive, Stanford, CA 94305, USA. E-mail: ndorn@stanford.edu

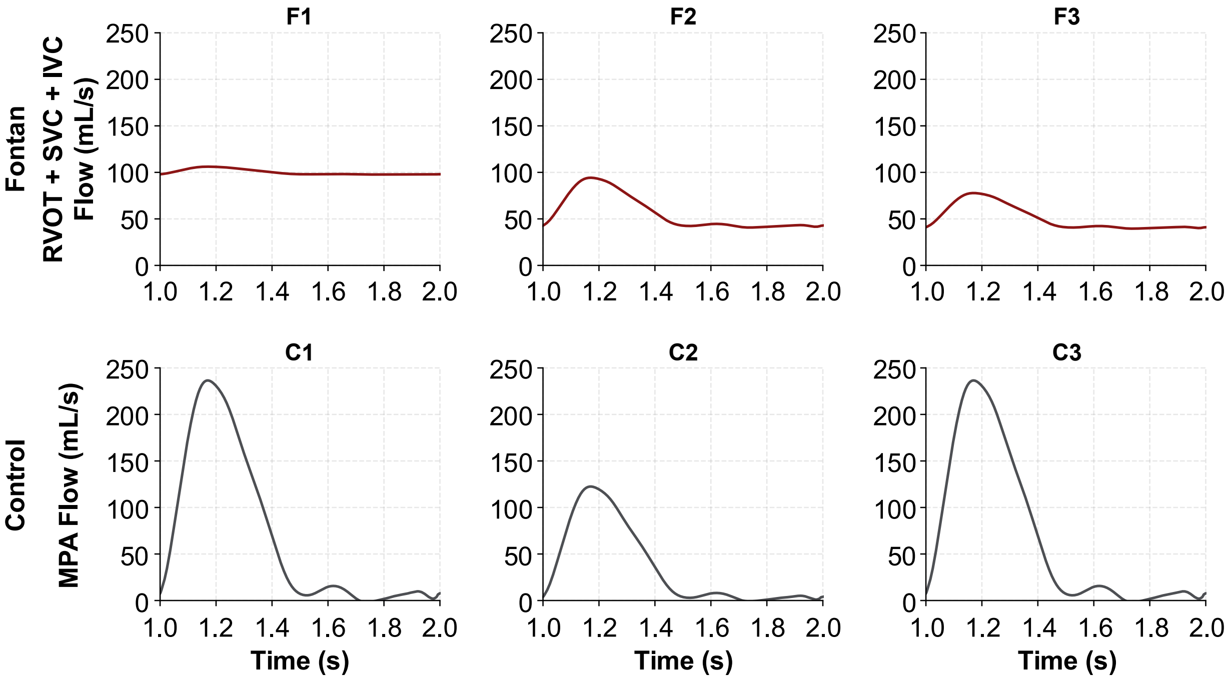


Figure S1: simulated inflow at the MPA for control and Fontan sheep

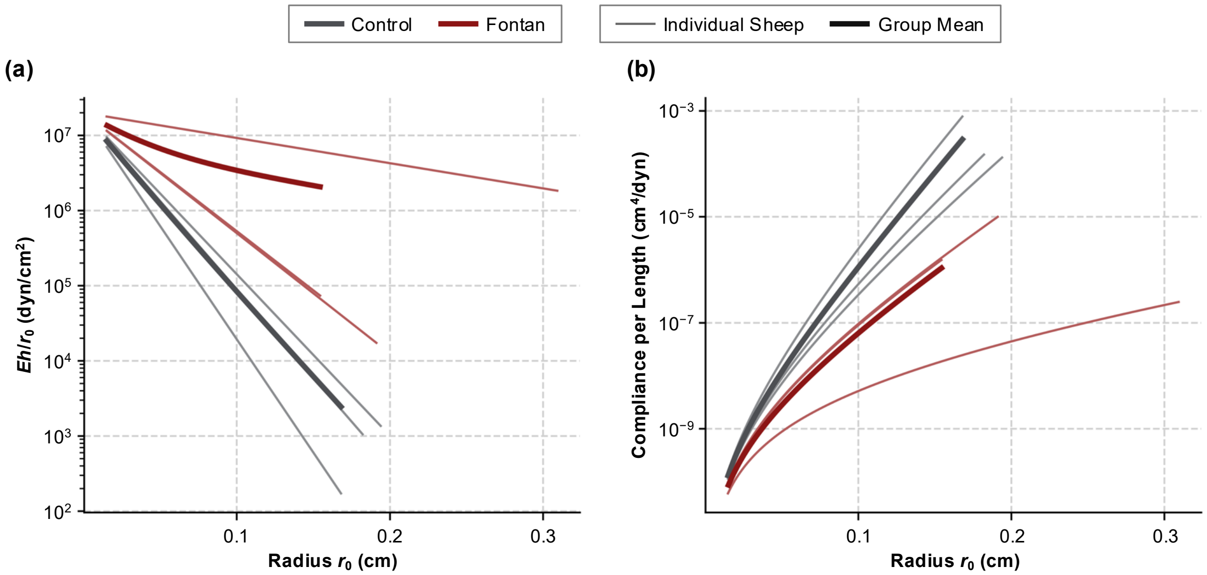


Figure S2: stiffness and compliance per unit length for the range of radii in the structured-tree boundary conditions of control and Fontan sheep

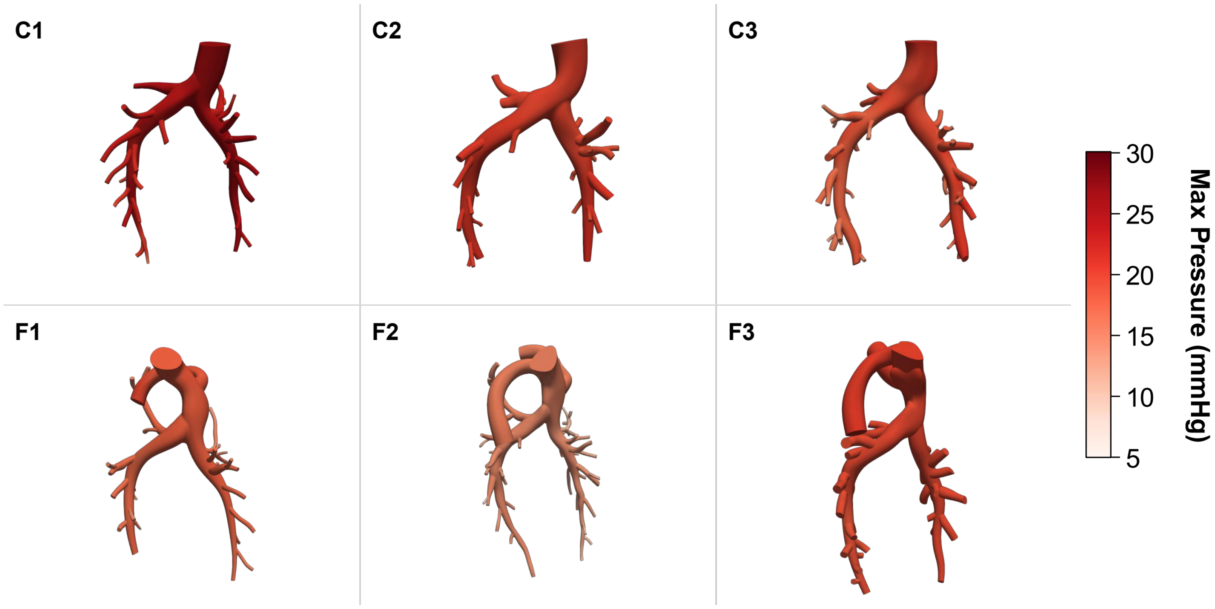


Figure S3: Representative surface plots of maximum pressure for all subjects

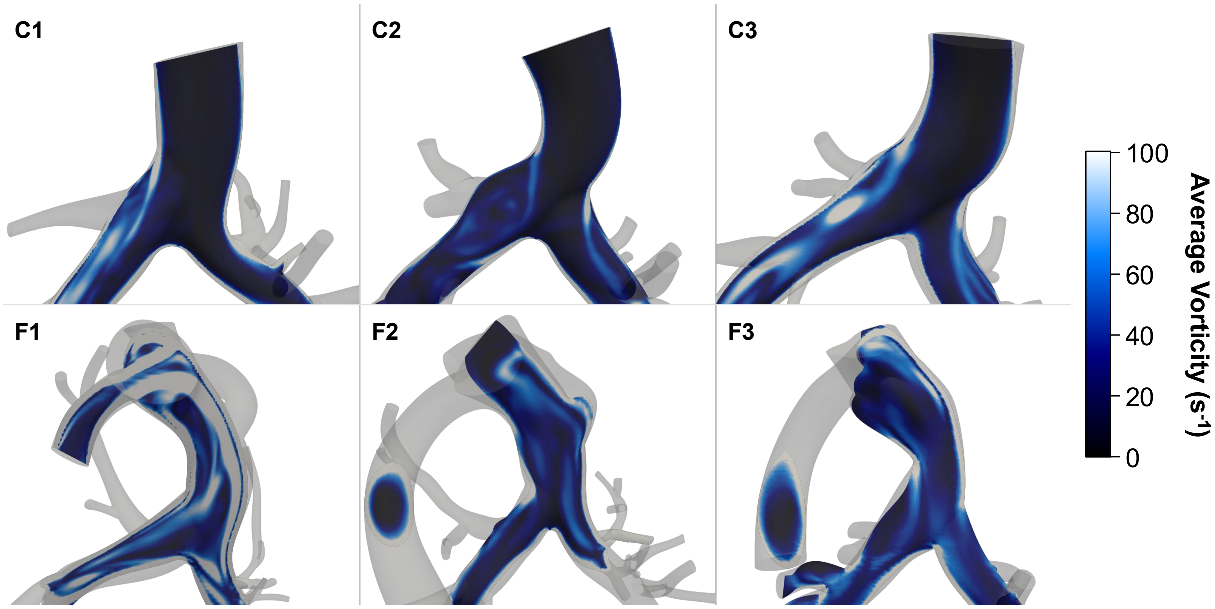


Figure S4: MPA slice plot of vorticity for all subjects

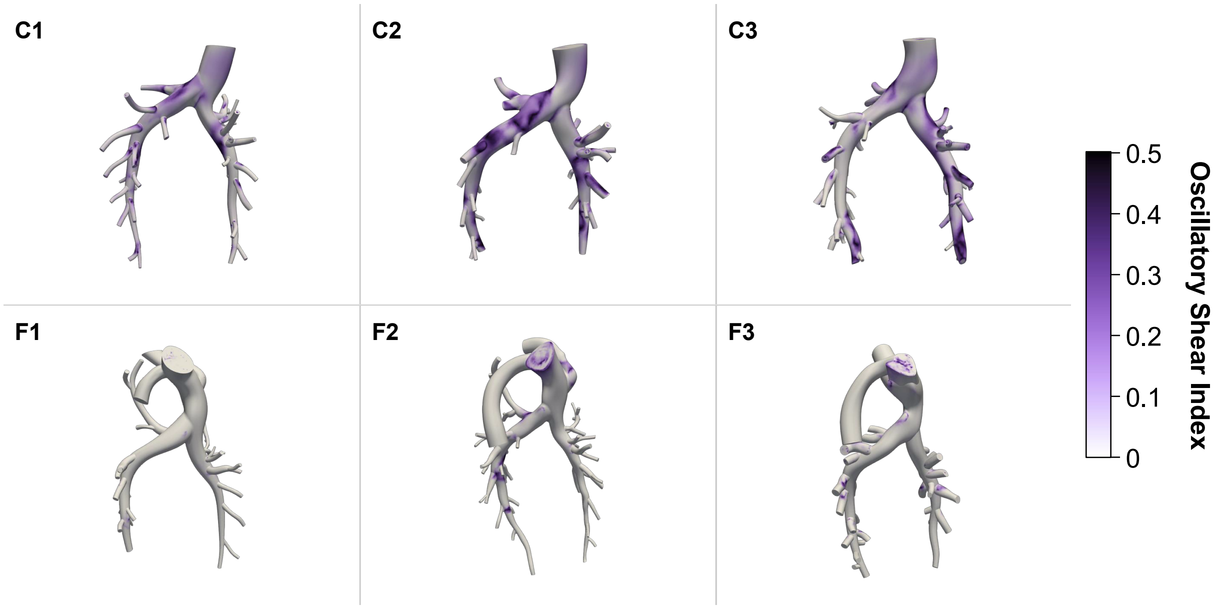


Figure S5: Representative surface plots of oscillatory shear index for all subjects

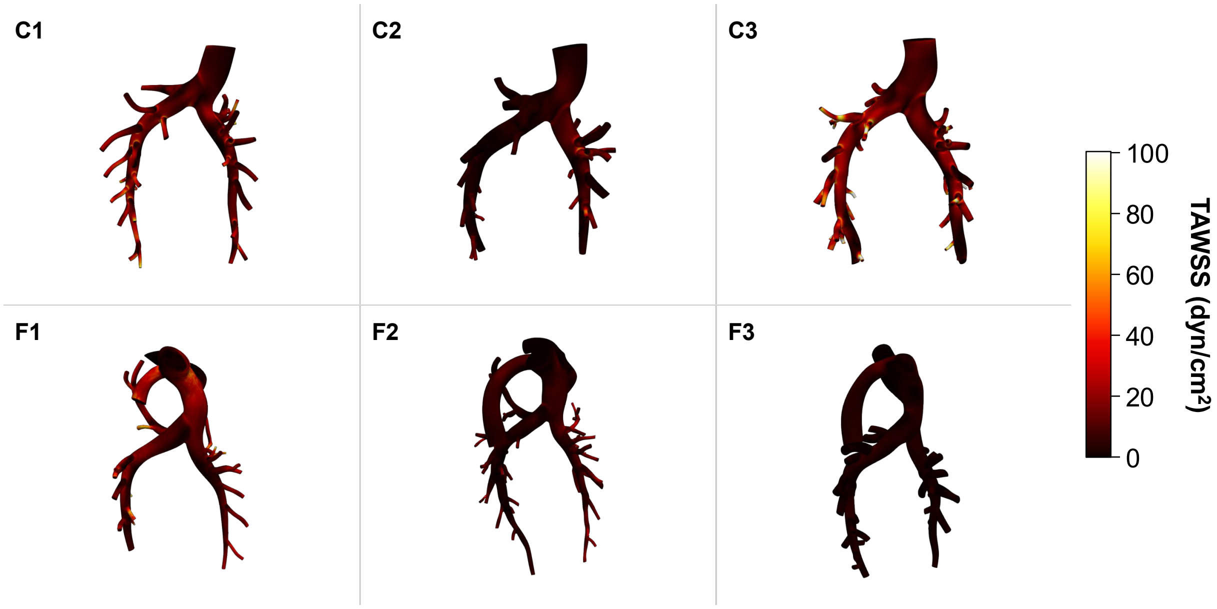


Figure S6: Surface plots of time-averaged wall shear stress (TAWSS) for all subjects

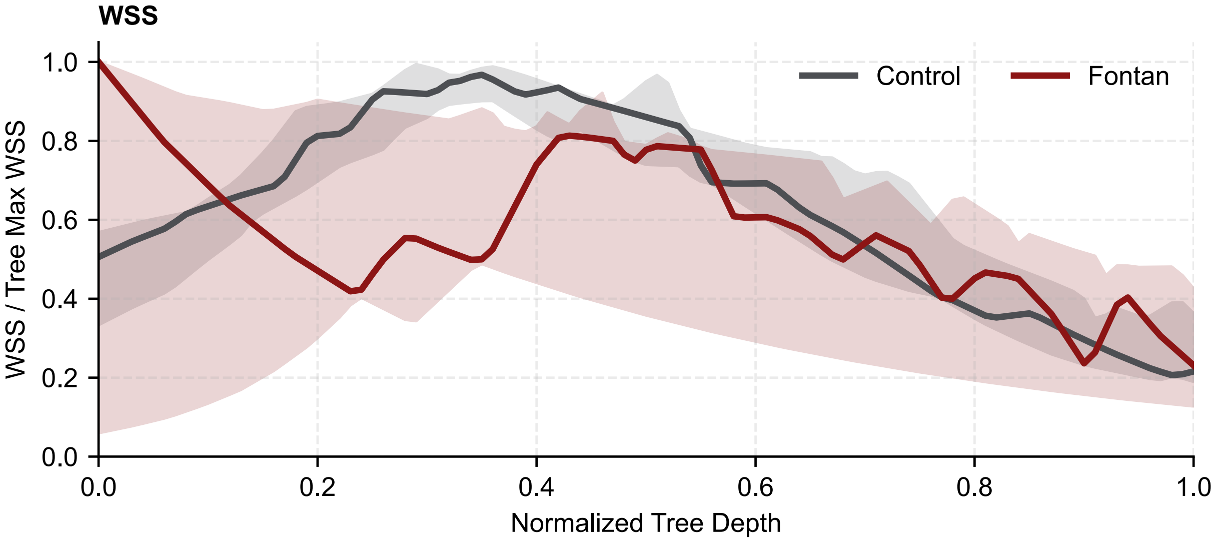


Figure S7: Normalized wall shear stress (WSS) as a function of normalized tree depth for control (gray) and Fontan (red) groups. For each outlet tree, the per-generation median of time-averaged WSS is divided by that tree's maximum. Lines show the median and shading the interquartile range across outlet trees.

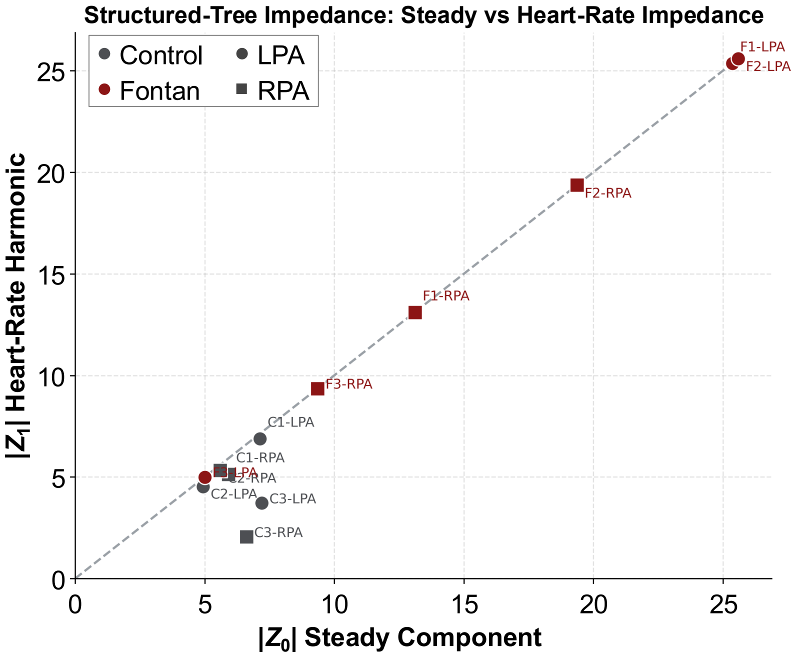


Figure S8: Steady ($Z_0$) vs. first-harmonic ($Z_1$) impedance for structured trees in control and Fontan subjects

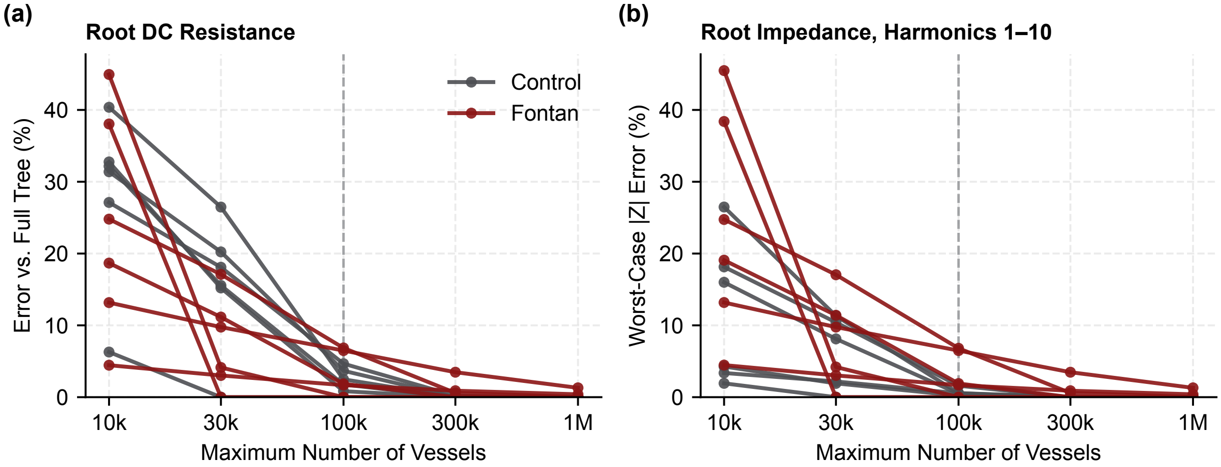


Figure S9: Convergence of the structured-tree root impedance with the maximum number of vessels. (a) Error in root steady (DC) resistance and (b) worst-case error in root impedance magnitude over cardiac harmonics 1–10, each relative to the full (uncapped) tree, for the 12 tuned structured trees (control, gray; Fontan, red). The dashed line marks the 100,000-vessel cap used in this study, at which all errors are below 7% (median 1.8% for DC resistance and 0.55% for harmonics 1–10).
